# Comparing intrinsic timescales from neurons to field potentials in the human brain

**DOI:** 10.64898/2026.12.10.773073

**Authors:** Yaneri A. Ayala, Hannah Portmann, Ryan M. Calmus, Christopher M. Garcia, Hiroto Kawasaki, Matthew A. Howard, Athina Tzovara, Christopher I. Petkov, Joel I. Berger

## Abstract

Neural systems process and integrate multiscale signals, exhibiting a diversity of intrinsic timescales that are disrupted in brain disorders. Although initial discovery of a hierarchy of intrinsic timescales was based on single-unit activity (SUA) in animal models, human studies largely rely on mesoscopic measures assumed to correlate with SUA. We conducted a direct test of the relationship between intrinsic timescales estimated from baseline SUA and local field potentials (LFP) measured at the same recording locations in 22 patients undergoing epilepsy monitoring. We observed a hierarchical organization of SUA and LFP intrinsic timescales individually, progressively increasing along the sensorimotor to association axis. A significant correlation between SUA and LFP signals was evident in the broadband LFP but not for specific LFP frequency bands. Our results elucidate the relationship between single-neuron intrinsic timescales and a mesoscopic measure, providing insights into the correspondence between intrinsic timescale measures across the brain hierarchy.

## INTRODUCTION

For optimal function in natural environments, neural systems dynamically vary their activity across multiple temporal scales [1–5], constrained by their structural and functional properties [1, 3, 6]. Intrinsic neuronal timescales (INTs) characterize the temporal persistence of fluctuations in baseline neuronal activity [7]. INTs are typically quantified by estimating the time constant of the exponential decay of the activity autocorrelation function across successive time lags [7, 8]. INT measures are thought to reflect the temporal windows over which brain networks integrate information [9, 10], are associated with the latency of sensory responses [11] and have been linked to cognitive, including mnemonic, functions [12, 13].

Across cortex, intrinsic timescales are generally shorter in sensory regions and progressively longer in higher-order brain areas [7, 14, 15]. Subcortical structures, in turn, can exhibit a separate hierarchy of timescales, with up to fivefold longer timescales than the median values observed in cortical regions [16]. The diversity in neuronal timescales has been associated with a range of microscopic to mesoscopic gradients, including local excitation strength and functional connectivity [1, 6, 15]. Furthermore, substantial variability in temporal dynamics exists among neurons within the same brain area [7, 16], reflecting the multiscale organization of neural processing. Crucially, the distribution of INTs within and between brain areas is disrupted in stroke [17], neuropsychiatric conditions [18–20], altered brain states such as sleep [15, 21, 22], and network reorganization after tissue resections [23]. As such, INTs have emerged as potential neurophysiological biomarkers of neural system temporal function and integrity [1, 2].

In nonhuman animals, INTs are regularly evaluated at the single-neuron level [7, 12, 13, 16, 24, 25]. By comparison, human INTs have primarily been characterized by using non-invasive recordings [26, 27] or with intracranial recordings of local field potentials (LFP) acquired through low-impedance clinical macro-contacts [11, 15, 21, 22]. Only recently have SUA timescales been estimated in humans from the medial temporal lobe, including the amygdala and hippocampus, and medial frontal cortices, including the anterior cingulate and orbitofrontal cortices [28].

Because neural signals recorded at different spatial scales capture distinct neurophysiological processes [29], understanding the relationship between LFPs and spiking activity remains an active area of interest [30–34]. One long-standing view is that SUA spiking activity is reflected in LFP high-gamma activity [35], and modulated by slower oscillations [36, 37]. However, more recent evidence has challenged the former view [32, 34]. Therefore, a key question is how an area’s intrinsic timescales are organized from SUA levels to mesoscopic scales reflecting population neural activity.

To bridge micro and mesoscopic scales in humans, a direct test of SUA and LFPs across multiple frequency bands is required. Direct comparisons of INTs derived from these signals within the same species, participants and brain sites remain limited, with existing findings in animal models yielding potentially divergent results [26, 38]. Comparison of SUA- and electrocorticographic-LFP data across different monkey datasets has shown that timescales from both SUA and LFP signals exhibit similar patterns of variation across cortical areas [26]. In contrast, simultaneous recordings of SUA and intracortical LFPs with laminar arrays, obtained in the same animal, do not show a strong association between single unit and LFP INTs across cortical layers [38].

In this study, we evaluated spiking and LFP baseline activity recorded at the same locations with electrodes containing high-impedance microwires across multiple human brain regions. Specifically, in several datasets obtained in 22 epilepsy monitoring patients, we estimated INTs from SUA and LFP activity across broadband and canonical frequency band activity and examined the relationship between these signals. We hypothesized that both human SUA and LFP timescales gradually increase following a common cortical hierarchical axis. To test this hypothesis, we evaluated and compared SUA and LFP timescales along an independently established sensorimotor-to-association (SA) cortical axis [39], as an index of the hierarchical processing stage. We observed a strong association of INTs with the cortical hierarchy separately for SUA and LFPs. However, the association between SUA and LFPs was significant only for the broadband LFP and was not a statistically evident association for individual frequency bands. This study provides a direct assessment of the hierarchical organization of human single-neuron timescales and its relationship to a mesoscale measure in the local field potential.

## RESULTS

We studied the temporal dynamics of human single unit activity (SUA, *n* = 2,417 neurons) and local field potentials (LFP, *n* = 3,464 channels) recorded with high-impedance microwires from 22 epilepsy monitoring patients, by estimating the autocorrelation decay time constant (see below and *Methods*). Ad-Tech Behnke-Fried microwire recordings were obtained from the terminal location at the tip of the electrode in cortical and subcortical structures (Figure 1A).

**Figure 1.**
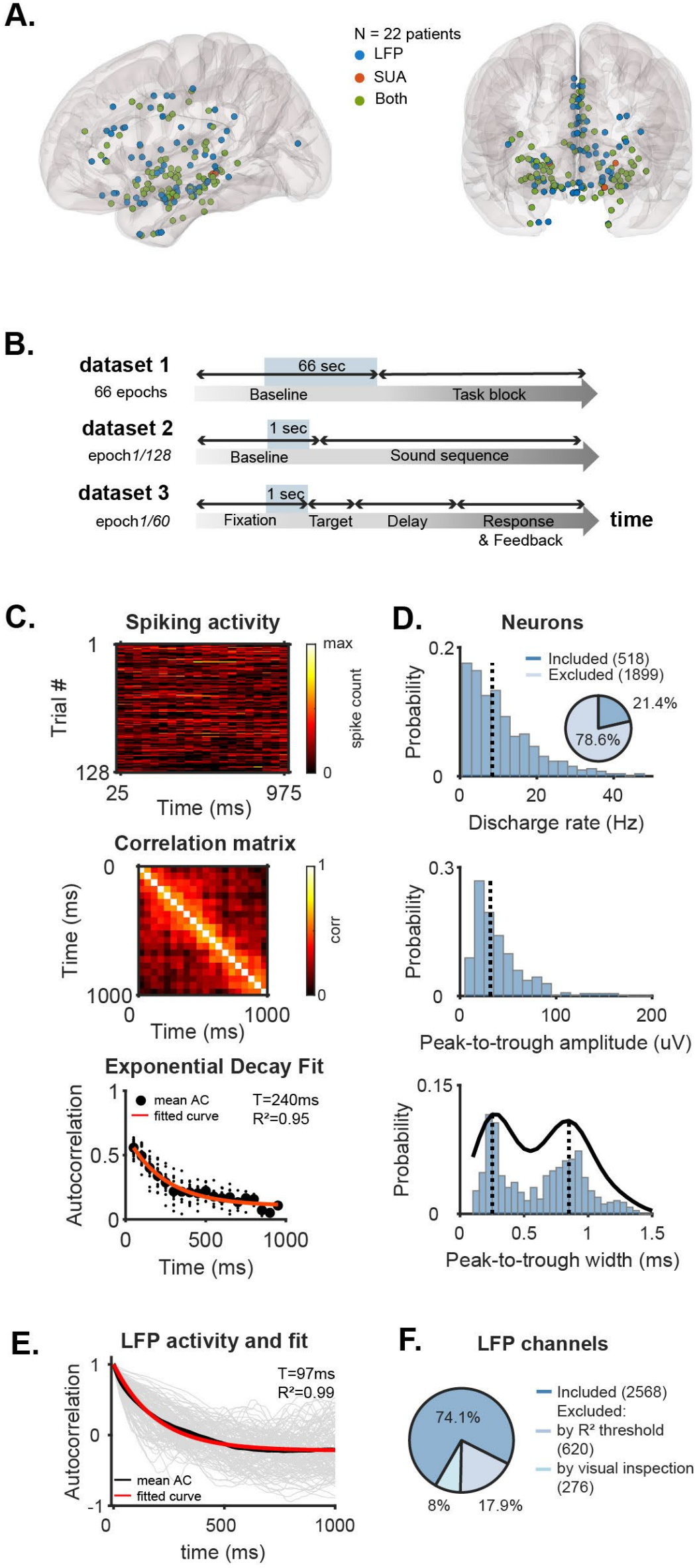
Electrode coverage and estimation of intrinsic timescales from single-unit activity (SUA) and local field potentials (LFPs) **(A)** iEEG electrode coverage across participants, displayed in lateral and coronal views. Electrodes shown include those with LFP and/or SUA recording analyzed in this study. **(B)** Baseline activity periods used to estimate the intrinsic timescale across the iEEG databases. **(C)** Estimation of SUA time constants. Spiking activity was first binned (top), followed by the estimations of time-lagged correlations (middle). The decay time constant was then calculated by fitting a single-exponential decay function to the average autocorrelogram (AC) across time lags (bottom). Error bars represent the standard error of the mean (SEM). T: time constant. R^2^: coefficient of determination. **(D)** Distribution of spiking features across neurons included in the timescale analysis. Dotted lines indicate the mean values. **(E)** Estimation of LFP timescales by fitting the same decay function over the average auto-correlogram (AC) across epochs. **(F)** Proportion of channels included and excluded from the LFP timescale analysis.

Using 1-s epochs of baseline activity across three datasets (Figure 1B; 39 SUA and 46 LFP recording sessions), we estimated neuronal time constants following established approaches [7, 11, 12]. To estimate SUA time constants, we calculated spike counts in consecutive bins and computed Pearson’s correlation coefficients between pairs of bins separated by varying time lags. We then estimated the single-neuron decay time constant (τ) based on an exponential decay function fitted to the average spike-count autocorrelogram (Figure 1C). Neurons whose fits met the inclusion criteria (*see Methods*) were further analyzed (*n* = 518, 21.4%). These neurons had features (Figure 1D) such as peak-to-trough spike amplitudes larger than 25 µV (63%; 31.67 ± 29.53 µV), discharge rates lower than 15 Hz (74.7%; 8.43 ± 8.77, median ± std) and narrow- or broad spike waveforms with peak distributions at 0.25 and 0.85 ms waveform width, respectively (Sarle’s bimodality coefficient = 0.57). Using the same exponential decay function over the average autocorrelogram on microwire data across epochs (see *Methods*), we estimated the LFP timescales per channel (Figure 1E).

### Organization of spiking timescales across the human brain

We studied the variability in timescales across brain areas by estimating population timescales as the decay of the autocorrelation averaged across neurons. Among the ten brain regions recorded (Fig. 2A), the largest proportion of neurons was recorded in the hippocampus (*n* = 124), whereas the smallest proportion was recorded in Heschl’s gyrus and the temporal pole (*n* = 9). Across cortical areas, SUA time constants were shorter in auditory cortex (92 ms; 60-124, 95% Confidence Interval [CI]) and longer in frontal areas such as the gyrus rectus (259 ms; 168-351, 95% CI). Among subcortical regions, SUA time constants were shortest in the amygdala (84 ms; 76-91) and longer in the basal ganglia (210 ms; 169-252, 87% striatal neurons, see Figure 2A). Population fits (Figure 2B) and time constants (Figure 2C) were similar to those estimated from averages of individual SUA time constants. Differences between population time constants and averages of SUA were further diminished after removing outlier neurons (Figure S1A). A linear mixed-effects model (LME) revealed significant differences in time constants across brain regions after accounting for variability across databases, participants, and sessions nested within participants (*F*(9,479) = 4.79, *p* < 0.001). Furthermore, among brain areas that consisted of several subregions and were densely sampled, we observed a timescale gradient that significantly increased from the caudal to rostral axis of the cingulate cortex (LME; β = 103.05, *p* < 0.001) but no significant differences were present along the anterior-posterior hippocampal axis (*p* = 0.363, Figure 2D,E).

**Figure 2.**
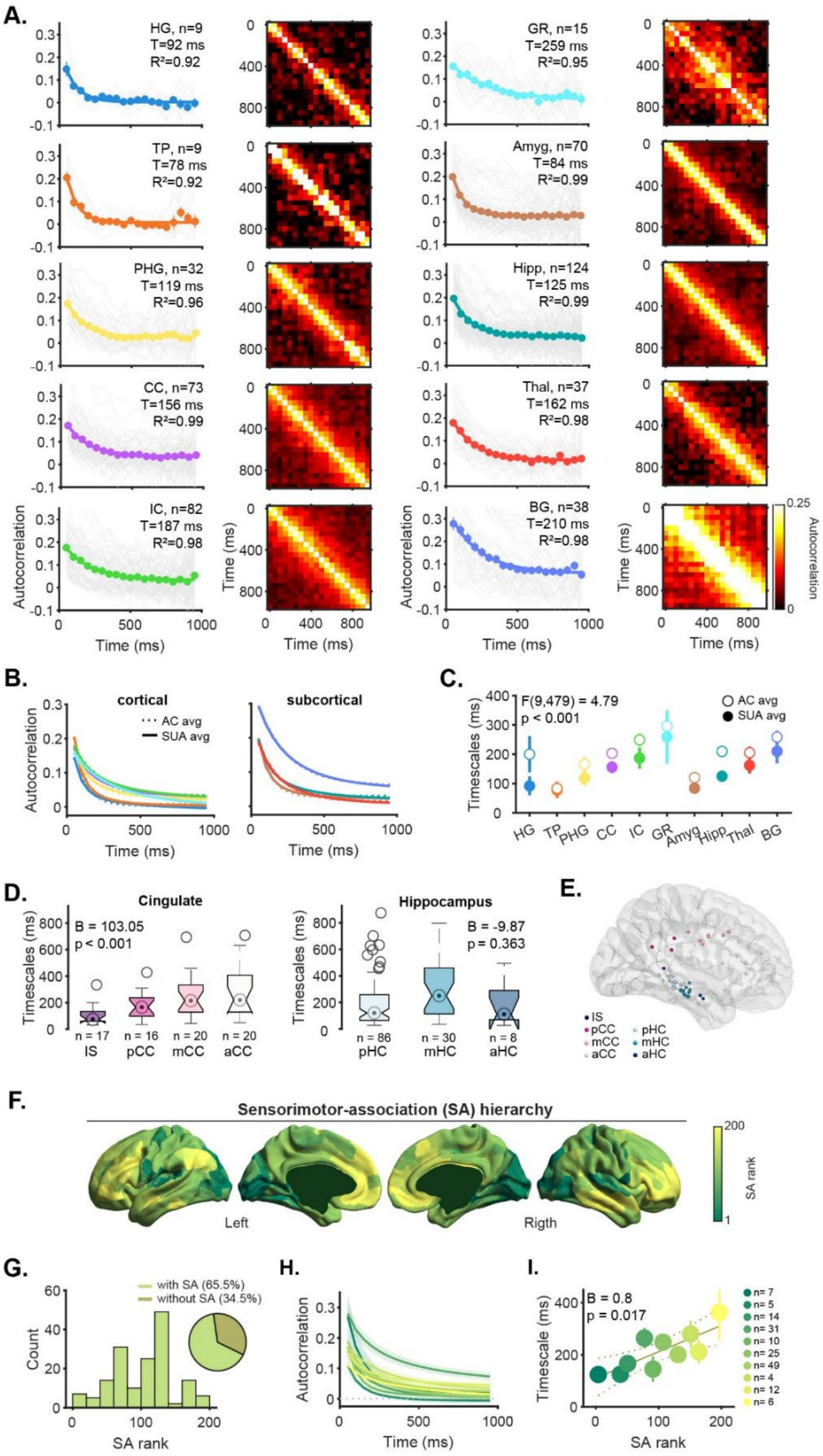
Intrinsic SUA timescales across brain areas and along the sensorimotor-association hierarchy. **(A)** SUA timescales across brain areas. Left: Individual neuronal autocorrelograms (gray lines), average autocorrelogram (color circles), and corresponding fitted exponential decay functions (colored lines). Error bars represent the SEM. Right: Average autocorrelation matrices across neurons for each brain area. *HG*; Heschl’s gyrus; *TP*: temporal pole; *PHG*: parahippocampal gyrus; *CC*: cingulate cortex; *IC*: insular cortex: *GR*: gyrus rectus; *Amyg*: amygdala; *Hipp*: hippocampus; *Thal*: thalamus; *BG*: basal ganglia. **(B)** Population exponential fits estimated from averaging the individual SUA fits (SUA-avg) or as the resulting curve fitted to the average autocorrelogram (AC-avg). **(C)** Population timescales per brain area obtained by averaging individual SUA time constants (SUA-avg) or by fitting the exponential decay function to the average autocorrelogram (AC-avg). Error bars represent the SEM (SUA-avg) or 95% confidence intervals (CIs; AC-avg). F-statistics and p-value are derived from ANOVA applied to the LME model coefficients to test the effect of brain area on SUA time constants. **(D)** Boxplots of SUA timescales across cingulate and hippocampus subregions, shown for visualization purposes. The estimated slope (β) and corresponding p-value (*p*) are derived from the LME model testing the effect of the anterior-posterior coordinate of the recording sites on SUA time constants. Box heights correspond to the interquartile range, horizontal lines within boxes indicate the median, and outer circles indicate outliers. *IS*: isthmus; *p*-, *m*-, *a*CC: posterior-, medial-, anterior cingulate cortex. *p*-, *m*-, *a*HC: posterior, medial, anterior hippocampus. **(E)** Recording locations of neurons within the cingulate and hippocampus subregions, color-coded according to the subregions indicated in (D). **(F)** Distribution of the sensorimotor-association (SA) ranks [39] across cortical areas, displayed in medial and lateral views of each cerebral hemisphere, using the Schaeffer brain parcellation as described previously [3]. **(G)** Distribution of SA ranks across neurons with an assigned value. **(H)** Average exponential decay functions across individual SUA fits, grouped by SA deciles. Deciles are color coded from green (first decile) to yellow (tenth decile). Shaded areas are the SEM. **(I)** SUA timescales across SA-ranks. Average SUA time constants, grouped by SA deciles, with a linear regression line and corresponding 95% C.I.s shown for visualization purposes. Error bars represent the SEM across neurons within each decile. The estimated slope (β) and p-value (*p*) derived from the LME model testing the effect of SA rank on SUA time constants.

Next, moving beyond pre-defined mesoscopic regions of interest, we determined whether and how the SUA time constants vary along the cortical hierarchy by mapping each neuron’s location onto an established measure of the human brain’s hierarchical organization, the sensorimotor-association (SA) axis [39]. The SA axis (Figure 2F) is derived from the systematic variation of multiple datasets including microstructural, macrostructural and functional features from sensorimotor to higher-order association cortices [39]. Neurons outside of the subcortical structures (*n* = 249) were mapped to an SA rank based on the MNI coordinates of the recording microcontact relative to the SA rank of that location. The neurons with assigned SA ranks (*n* = 163) were then grouped into SA deciles for visualization, with most of the neurons falling within the intermediate deciles (Figure 2G). The temporal dynamics of spontaneous activity varied progressively across deciles, as reflected in the average fitted curves (Figure 2H). Importantly, SUA timescales exhibited a hierarchical organization along the SA axis, significantly increasing from faster to slower timescales with increasing SA rank, *i.e.*, from low- to higher-order areas. (LME: β = 0.8, *p* = 0.017, Figure 2I). Unlike the observed time constant effect, the coefficient of determination of the exponential fit (*p* = 0.262) or firing rate of neurons (*p* = 0.821; see Fig. S1B) did not change with SA rank. Overall, the results indicate that timescales of human neurons are organized along the SA hierarchy independently of their activity strength.

To further investigate the functional properties of human SUA timescales, we examined the correlation of the firing activity between pairs of neurons. Because neuronal correlations may decrease with the distance between neurons [40], we restricted the analysis to neuron pairs recorded by the same Behnke-Fried electrode, *i.e.*, set of eight microwires. To this end, we calculated the average pairwise correlation between the spike count of simultaneously recorded neurons during the same 1-s baseline period. The time constant contrast between pairs of neurons (τ_c_) was quantified using the normalized absolute difference between their timescales (Methods, *Equation 2*, Figure S2A. This measure varies from 1 for neurons with identical timescales and 0 for neurons with maximally different timescales. We then averaged pairwise neuronal activity correlations within τ_c_ deciles for visualization. Neurons with larger timescale similarity exhibited larger positive correlations (LME: β = 0.045, *p* = 0.018; Figure S2B). We found no significant difference in timescales between neurons with narrow- and broad-spiking waveforms, segregated according to the distribution of their peak-to-through width (LME: β = - 3.928, *p* = 0.789; Figure S2C). Additionally, neurons were classified into four groups using k-means clustering based on their spike duration, firing rate, and firing regularity, with the number of clusters (*n* = 4) determined by the average silhouette score (Figure S2D). There was no significant effect of cluster type on the timescales (*F*(3,514) = 1.04, *p* = 0.374, Figure S2E). Taken together, these results support the notion that spiking timescales reflect network-level interactions rather than properties of individual neurons.

### Organization of LFP microwire timescales across the human brain

LFP broadband activity recorded with microwires also exhibited variable time constants across brain areas (Figure 3A, B). A linear mixed-effects model revealed a significant effect of brain region on timescales (*F*(9,2353) = 5.492, *p* < 0.001), after accounting for variability across databases and participants (*Methods*). We observed only a slight trend in the time constants across subregions of the cingulate cortex (β = 12.403, *p =* 0.079), and similar to the SUA results (Fig. 2D), no significant variability in the time constants across subregions of the hippocampus (β = 0.774, *p* = 0.659, Figure 3C,D).

**Figure 3.**
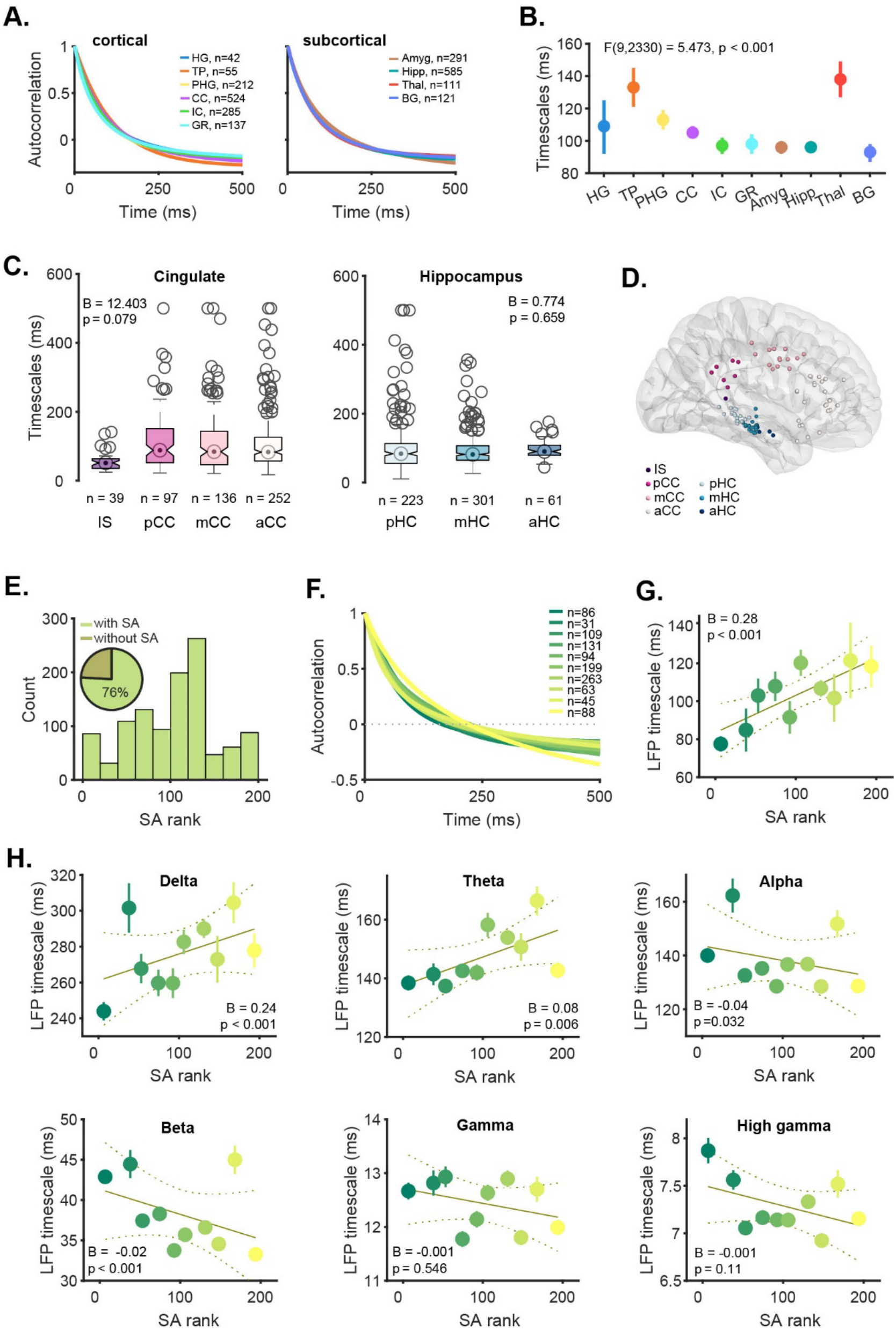
Intrinsic microwire LFP timescales across brain areas and along the sensorimotor-association hierarchy. **(A)** Average exponential fit across LFP channels for each brain area. Abbreviations are as indicated in Figure 2A. **(B)** Population timescales across brain areas, estimated by averaging individual LFP time constants. Error bars represent the SEM. **(C)** Boxplots of LFP timescales across cingulate and hippocampus subregions. Same format as in Figure 2D. **(D)** Recording locations of LFP channels within the cingulate and hippocampus subregions, color-coded according to the subregions shown in (C). **(E)** Distribution of the SA ranks across LFP channels with an assigned value. **(F)** Average exponential decay functions across individual SUA fits, grouped by SA deciles. Colors are as indicated in Figure 2H. **(G)** LFP timescales across SA-ranks. Same format as in Figure 2I. **(H)** LFP timescales across SA-ranks for individual LFP frequency bands. The *p*-values are FDR-adjusted. Same format as in Figure 2I.

Recording contacts located outside of the subcortical regions with LFP activity were mapped to the SA axis (*n* = 1,109 out 1,460, Figure 3E), and like the SUA, most of the sites were within intermediate SA ranks. Consistent with the observation from SUA data, LFP timescales gradually increased along the SA hierarchy, exhibiting a significant gradient across the SA axis (β = 0.28, *p* < 0.001; LME, Figure 3F, G). Next, we further dissected the hierarchical organization of LFP timescales in the same recording channels across canonical frequency bands. LFP timescales significantly increased with SA rank in the delta (β = 0.237, *p* < 0.001) and theta bands (β = 0.08, *p* = 0.006, Figure 3H), whereas they significantly decreased in the alpha (β = -0.041, *p* = 0.032) and beta bands (β = -0.023, *p* < 0.001). No significant association was found in the gamma (β = -0.001, *p* = 0.546) and high-gamma bands (β = -0.001, *p* = 0.11, Figure 3H).

### Comparing LFP and SUA timescales

Given the observed significant direct association between time constants and the human brain hierarchy in SUA and certain LFP frequency bands, we examined the relationship between LFP and SUA timescales along the SA axis by grouping time constants into SA deciles. Consistent with the observation that both spiking and broadband LFP time constants scaled significantly with cortical hierarchy, as indexed by the SA axis (see Figure 2I and 3G), we observed a positive correlation between the average SUA and broadband LFP time constants across SA deciles (Spearman’s rank correlation, ρ = 0.685, *p* = 0.035, Figure 4A). However, no significant correlation was found between SUA and LFP time constants across individual LFP frequency bands (Figure 4B).

**Figure 4.**
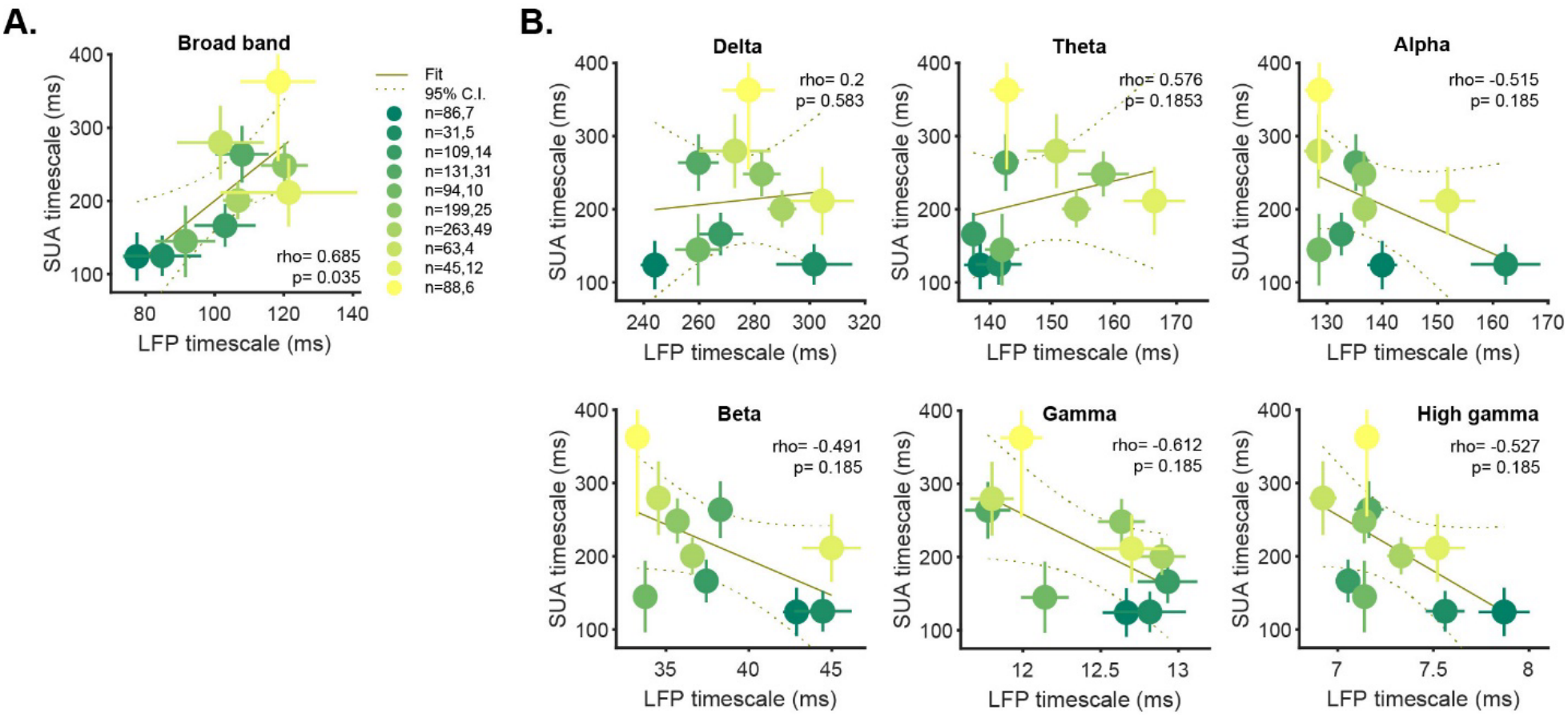
Relationship between SUA and LFP timescales across the sensorimotor-association hierarchy. **(A)** Distribution of neurons and LFP channels across SA-rank deciles. **(B)** Correlation between average SUA and LFP timescales across SA-rank deciles. Spearman’s rank correlation coefficient (rho) and corresponding p values are indicated. Same format as Figure 2I. **(C)** Correlation between average SUA and LFP timescales across individual LFP frequency bands. Same format as in (B). The p values are FDR-adjusted.

## DISCUSSION

Understanding the temporal architecture of the brain through neurophysiological biomarkers of neural system integrity is an active area of research with clinical interest [17–20, 41]. An important timely question is whether neuronal time constants are reflected in mesoscopic measures commonly acquired in human studies, including LFP, EEG and resting-state fMRI activity [14, 18, 22, 38, 42]. We studied the hierarchical axis of organization of INTs examined in the human brain with both SUA and LFPs from the same brain regions, providing a direct first test of their correspondence, evaluated from microscopic to mesoscopic scales.

### SUA intrinsic timescales

Extending prior work on SUA INTs in the human brain [28], we evaluated SUA INTs from prior reported recording locations and additional brain areas, including auditory cortex, for which we observed a similar INT range to those reported in monkey SUA [43, 44]. Additionally, we revealed a posterior-to-anterior INTs gradient in the cingulate, potentially reflecting the regional differences in its extensive structure and function [45]. Across subcortical structures, amygdala and hippocampus INTs were similar to those previously estimated in humans using an inter-spike interval-based approach [28]. The longest time constants were found in the basal ganglia with values overlapping those reported in the macaque striatum [24, 44]. Additionally, motivated by the observation of correlated firing between neighboring neurons during spontaneous activity [46], we quantified pairwise neuronal interactions. We observed that neurons with larger similarity in their time constants also had stronger trial-to-trial correlated firing patterns, which may result from shared inputs and stronger recurrent dynamics that promote coordinated activity and constrain their activity to a similar temporal regime [47, 48]. Furthermore, we found no significant differences in INTs across neurons clustered by individual discharge and spike waveform features. Therefore, our findings are consistent with the notion that INT organization is conserved with nonhuman primates [28], and that SUA timescales reflect the functional architecture of the networks in which the neurons are embedded [1, 6, 7].

### Cortical gradients of site-specific SUA or LFPs intrinsic timescales

Cortical processing spans sensory, motor and association regions [49] supported by hierarchically organized neurobiological properties [50, 51]. This hierarchical organization can be captured by measures such as the archetypal SA axis [39], based on the average of several structural and functional map gradients. By mapping the recording sites on the SA axis, we revealed a direct association of SUA and broadband LFP timescales with SA gradients, seen as longer time constants in hierarchically higher brain sites. However, time constants from individual LFP frequency bands exhibited distinct direct or inverse associations with the SA cortical gradient. Namely, while INTs from low-frequency bands (delta, theta) showed a direct association with the SA axis, INTs from the mid-frequency bands (beta, alpha) were inversely associated, and INTs from high-frequency LFP bands (high-gamma, gamma) were not significantly associated with the SA axis in this study. The observed topography of INTs throughout the SA axis, for SUA and the broadband LFP, is consistent with the observation that time constants estimated from fMRI signals progressively increase along the same SA axis [27]. Taken together, cortical INTs vary systematically at the cellular-, meso- and macro-scale from sensorimotor to association cortical areas. Therefore, INTs are a structured feature of human cortical organization in the temporal domain gradually increasing along the SA brain hierarchy together with other features of neural variability [3, 41].

### Relationship between LFP and SUA timescales

Although SUA and LFP INTs co-vary with the SA axis, testing for their direct association is required to rule out the possibility that each is independently correlated with the SA axis but not each other. LFPs are thought to arise from both locally generated and distal synaptic and transmembrane currents produced by populations of brain cells in the vicinity of the electrode, whereas unit activity reflects the integration of these synaptic currents leading to action potentials [29, 52]. By using high-impedance BF electrodes, we were able to compare INTs from LFPs and SUA at the same recording areas. In the direct comparison of LFP and SUA time constants along the SA hierarchy, we observed a significant monotonic relationship with SUA timescales only for broadband LFP activity. Our direct comparison of intracranial activity is generally consistent with a previous report of INTs inferred from SUA and electrocorticographic-LFPs in similar brain areas from different monkeys [26]. Also, our results are consistent with relationships between time constants and neural hierarchies reported separately for each neurobiological signal in different species with SUA, LFPs/EEG and fMRI [42]. However, a laminar array recording study of monkey motor cortex, while showing significant differences in time constants across cortical layers in the LFP, did not show a similar effect in the SUA [38].

Previous studies have shown that neuronal firing rates correlate with specific LFP frequency bands [30, 35] and other mesoscopic signals, such as fMRI [53]. Traditionally, high-gamma activity has been considered to reflect local unit activity [35], although more recent direct assessment has challenged this assumption [32, 34]. Slow oscillations, and particularly in the theta range, have been suggested to help to organize spiking activity [36, 37]. However, our results did not demonstrate significant correlations between SUA time constants and individual LFP frequency bands. Instead, the results warrant caution when inferring a direct relationship between spiking activity and specific LFP frequency bands, as also noted elsewhere [34].

### Limitations of the study

It is important to note that our findings remain correlational and that future studies involving causal perturbation of single-unit activity with evaluation of its effects on field potentials in animal models will be valuable for identifying the causal mechanisms underlying the relationships observed here. We mainly recorded from midline brain structures from which Behnke-Fried microwire recordings are possible in epilepsy patients. It will be important to test the generalizability of our observations to other cortical areas where human spiking and LFP signals can be simultaneously recorded, which is currently rare outside of midline brain structures [54–57]. Comparisons with larger sample sizes may reveal significant correspondence between SUA and LFP time constants in individual frequency bands, revealing direct or inverse relationships, given the prominence of the bi-directional associations of the canonical LFP frequency bands and the SA axis.

## MATERIALS AND METHODS

Twenty-two adult neurosurgical patients (16 female, 22-61 years old; 42 ± 10 reported as median ± SD) were studied and provided informed consent to participate under Institutional Review Board approval at the University of Iowa (IRB #201911084). Research participation was voluntary, could be revoked at any time, and did not affect clinical treatment. The patients were diagnosed with drug-resistant epilepsy and underwent clinical iEEG monitoring during a hospital stay.

### Neurophysiological recordings

Recordings were performed in a custom-designed dedicated electromagnetically shielded facility within the University of Iowa Epilepsy Monitoring Unit, as the participants reclined in their hospital bed or chair. Multi-site neurophysiological activity was recorded through stereo electroencephalography (sEEG) depth electrodes (Ad-Tech Medical, Oak Creek, WI), placed in brain locations based solely on clinical need to identify seizure foci [58]. Ad-Tech Behnke-Fried hybrid sEEG electrodes containing microwires at the tip of the electrode allow recording single-unit activity and LFPs in the location of the microwires [59]. These BF electrodes consist of eight 39 μm diameter platinum-iridium high-impedance microwires that are insulated plus one uninsulated microwire used as reference. During the patient’s intraoperative sEEG implantation procedure, the clinical sEEG electrode is inserted as clinically intended, with the lumen of the electrodes allowing the microwires to protrude from the tip of the electrode. During this intraoperative procedure the microwires are cut under aseptic operating room conditions to be between 2 and 5 mm, to ensure that the microwires can record neuronal activity from around the area of the electrode tip and do not extrude further than necessary. During this intraoperative preparation step, each of the microwires is individually separated in a splayed pattern to ensure that microwires are well separated to record different single units across each microwire. All neurophysiological data were recorded using a Neuralynx Atlas System (Neuralynx, Bozeman, MT). High-impedance recordings were first passed through a preamplifier connected to the microwire tails of the BF electrode and were wrapped within the patient’s headwrap on top of their head (ATLAS-HS-36-CHET-A9, Neuralynx, Bozeman, MT). The headstage connector was then connected to the ATLAS data acquisition system. The signal across the microwires was then recorded with a 32 kHz sampling rate, filtered between 0.1 – 8000 Hz and referenced to the uninsulated microwire.

### Imaging and electrode location

A T1-weighted structural MRI scan of the brain was conducted for each participant both before and after the implantation of electrodes. The images were captured using a 3T Siemens TIM Trio, GE SIGNA or GE MAGNUS scanner. MPRAGE images had a spatial resolution of 0.78 × 0.78 mm, a slice thickness of 1.0 mm, and utilized a repetition time (TR) of 2.53 s and an echo time (TE) of 3.52 ms. To locate the recording positions on the preoperative structural MRI scans, these images were aligned with post-implantation structural MRIs. This alignment was achieved using a 3D linear registration algorithm (Functional MRI of the Brain Linear Image Registration Tool) [60] and custom-written MATLAB scripts (MathWorks, Natick, MA). Preimplantation MRI scans underwent cortical reconstruction processing using Freesurfer [61]. Electrode locations were co-registered for each participant to the MNI template of the brain, to derive MNI coordinates to help to localize the micro- and macro-contact recording locations. Microwire bundles were verified to be within gray matter. Coordinates of microwire locations were visualized on an *fsaverage* MRI template showing the brain regions of interest, using custom-written MATLAB scripts.

### Datasets and recording sessions

Single-unit and LFP activity were collected from 39 and 46 recording sessions, respectively, across the 22 patients. We included baseline activity or silent periods between testing trials from three datasets. The number of sessions for LFP/SUA data was as follows: *<u>Dataset 1</u>*: 16/10; *<u>Dataset 2</u>*: 20/20; *<u>Dataset 3</u>*: 10/9. For each of the three datasets we extracted the same number of epochs (1 s in duration) per session (dataset 1, n=66 epochs; dataset 2, n = 128; dataset 3, n = 60). *<u>Dataset 1</u>*: silent periods between task blocks; *<u>Dataset 2</u>*: baseline activity between trials of a non-attentive listening task; *<u>Dataset 3</u>*: pre-trial baseline activity during an auditory working memory task. None of the tasks are known to have carryover effects that are known to influence the baseline periods of activity under study here.

### SUA signal processing

Signals from high-impedance electrodes were first converted to MATLAB format, common average re-referenced to all high impedance microwire contacts on the same electrode, denoised with an implementation of the demodulated band transform [62].

Spike sorting was performed using an automated procedure with subsequent curation to remove artifactual spiking activity or multi-unit clusters, as described below. Spike signal detection was performed using an algorithm implementing high-order spectral decomposition to aid in pattern recognition and identify individual features [63]. Briefly, filters were estimated for potential candidate single neuron waveforms for each channel through a process related to blind deconvolution. Extracted features were then clustered using a non-parametric method as implemented in the WaveClus3.0.3 software package [64] (dataset 1 and 2, MATLAB R2024b) or using a parametric Gaussian mixture model (dataset 3, MATLAB R2022a, Mathworks Inc). Spike features from the clustered activity were used to plot separate candidate waveforms.

The quality of the spiking activity across datasets was evaluated using the same approach, estimating spiking features using custom functions and the MLIB MATLAB toolbox. Single neurons were then curated and defined based on classical waveform shapes, amplitudes (minimum average amplitude of 10 uV), uniformity of waveforms across different spike times for each cluster, and inter-spike interval distributions that did not violate refractory periods (less than or equal to 2% of inter-spike intervals occurring within 1 ms). Spike times of putative neurons with firing rates ≥ 0.5 Hz were normalized to the epoch onsets.

### LFP signal processing

Following data conversion and re-referencing as described above, neural activity from the same microwires was further processed for extracting LFP signals. The signal was downsampled to 2 kHz, denoised and band-pass filtered (0.1–200 Hz) before obtaining 1-s epochs. The broadband LFP signals were visually inspected to exclude whole channels and individual epochs with persisting spiking activity or noise. To obtain the LFP signal at different frequency bands, data were first bandpass filtered in the delta (1–4 Hz), theta (4–8 Hz), alpha (8–12 Hz), beta (12–30 Hz), gamma (30–80 Hz) and high-gamma (80-150 Hz) ranges, then Hilbert transformed, and the power was obtained by squaring the absolute value of the analytic signal and log-transforming it as previously described [22].

### Timescale estimation

Both SUA and LFP timescales were estimated by a model-based approach widely used in the single-neuron [7, 8] and human intracranial LFP literature [11, 22] in which the autocorrelation of the neurophysiological activity is fit with a single exponential decay function (Equation 1) to extract the decay time constant.

To estimate the SUA time constant, we first binned the spike activity in consecutive non-overlapping 50 ms bins throughout the 1-s activity periods to construct a time-by-trial matrix for each neuron. From the pool of recorded neurons (n = 2,626), we included those with discharge rates >= 0.5 Hz and with non-zero average activity in each time bin (n=2,426). Next, we estimated Pearson’s correlation between binned spike activity at two different time bins and obtained the across-trial average correlation as a function of the lag between time bins. Finally, we fitted a nonlinear exponential decay function to the estimated autocorrelation with an offset as follows (Equation 1):

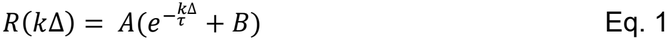

where *k*Δ indicates the time lag between two time bins, *A* corresponds to a scaling factor (amplitude), *B* reflects the offset, and the τ corresponds to the time constant or rate of decay. We employed the nonlinear ‘least-squares’ fitting procedure using the ‘Levenberg-Marquardt’ algorithm as implemented with the MATLAB *lsqcurvefit* function. To reduce the pool of neurons with poor fits, we only included neurons (n = 519; 21.4%) with coefficient of determination *R*² ≥ 0.25. Similar inclusion criteria based on the coefficient of determination (R^2^) of the fits have been adopted in previous SUA studies, reflecting a trade-off between retaining as many neurons as possible and ensuring adequate goodness of fit (e.g. R^2^ > 0.5) [13, 16, 24]. The fit function starting parameters were 0 < *A < 1.2*, -1 < *B* < 1, 0 < τ < 1000 ms. To extract the SUA population time constant, we fit the same decay function to the average spike count autocorrelogram from all the neurons.

LFP timescale estimation was performed following a previously described approach for broadband activity and power of specific frequency bands [22]. The autocorrelation functions were computed separately for every 1-s epoch per channel with a maximum lag of 500 ms using the *acf* function from Python’s statsmodels [65]. Subsequently, the autocorrelation functions of a channel were averaged over epochs and a nonlinear exponential decay function that followed equation 1 was fit per channel in a similar manner to that used for SUA, using the *scipy.optimize.curve_fit* function in Python [66]. The search parameter space was 0 < A, -1 < B < 1, 0 < τ < 500 ms and channels with coefficient of determination R² ≥ 0.7 across broadband and all frequency bands were further included for analyses. The parameter space is within the range of other LFP studies [22] and the R² criterion was added to exclude unreliable fits. To estimate population time constants, all channel time constants from a given population across participants were averaged. This was performed in the same way for the broadband signal and individual frequency bands.

### Sensorimotor-association rank estimation

The MNI coordinates of the recording sites were mapped to the Schaefer400 anatomical atlas using the *fieldtrip* function *ft_volumelookup* (ver 20221223) and then assigned to an SA rank as previously implemented [3]. The SA ranks gradually increase from 1 to 200 spanning sensorimotor to transmodal cortical areas as reported in [39].

### Pairwise spiking activity correlation

Correlated firing between neighboring neurons has been observed across neural systems during spontaneous periods [46, 67]. Here, we estimated the activity correlations between pairs of neurons simultaneously recorded by 1) the same BF electrode, *i.e.*, by any of the eight recording wires, or 2) by the same recording microwire. To assess the strength of similarity in the spontaneous fluctuations of two neurons, we estimated Pearson’s correlation of their activity across trials on a bin-by-bin basis. Correlations were performed using the same binned spike count matrices used for the time constant estimation (bin width 50 ms). Then, we obtained a single pairwise correlation value by averaging the coefficients across time bins. The similarity of the timescales of pairs of neurons was estimated by a normalized contrast index (τ_contrast_) indicated in Equation 2:

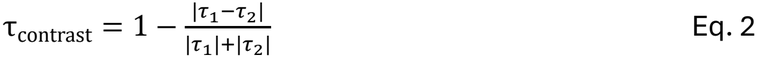

where *τ*_1_ and *τ*_2_ correspond to the timescale of each of the paired neurons.

### Neuron clustering

Neurons were classified as having narrow- or broad spikes using the valley (0.55 ms) of the distribution of peak-to-through widths as the classification threshold. Neurons with peak-to-trough widths below this threshold were classified as narrow-, whereas those with widths above it were classified as broad-spike waves. We estimated the Sarle’s bimodality coefficient (BC) of the peak-to-through distribution as:

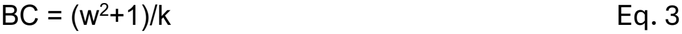

where *w* is the skewness and *k* is the kurtosis.

We clustered neurons based on their discharge rate, coefficient of variation of the discharge, and peak-to-through width of the spike waveforms. We defined the optimal number of clusters and clustered neurons using the MATLAB function *evalclusters* and *kmeans*, respectively.

### Statistical analysis

Neurons were pooled from sessions recorded across different days, and more than one session was collected for some patients. Therefore, the relationship between time constants and continuous (SA rank, MNI coordinate, firing rate) and categorical (brain area) variables of interest was assessed using a linear mixed-effect modeling approach. The model accounts for variability associated with databases and participants having recording sessions nested within participant in the following form:

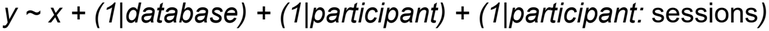

where *y* is the SUA time constant and *x* the variable of interest.

Similarly, to account for the hierarchical structure of electrodes within patients and within datasets, linear mixed-effects models were used to quantify the effects of categorical (brain region, MNI coordinate) and continuous (SA rank) variables of interest on LFP time constants. Dataset and participant were both used as independent (crossed) random-intercepts terms. This was done using the lme4 package in R. Satterthwaite’s degrees of freedom method was used for p-value estimation, by using the lmerTest package [68].The estimated slope, standard error, F statistics, and p-value of the ANOVA are reported. The LME model for LFP has the following expression:

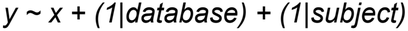

where *y* is the LFP time constant and *x* the variable of interest.

To address the relation between timescales and the anterior-posterior MNI coordinate of the recording sites within each brain area, the coordinates were normalized to the most rostral coordinate. To compare SUA and LFP timescales, the average time constants within SA-rank deciles were correlated between SUA and LFP using Spearman’s rank correlation. We ranked the time constants into deciles following previous approaches on characterizing neuronal variability along the SA axis [3] and to ensure a minimum number of observations per decile. Whenever statistical analyses on the LFP frequency bands were performed, the *p*-values were FDR adjusted using Benjamini-Hochberg correction.

## RESOURCE AVAILABILITY

### Data and code availability

The processed data and code to regenerate the main figures in the manuscript will be made available with manuscript publication. Due to confidentiality, raw patient data are not made publicly available. The IRB protocol under which these patients were consented specified that participants’ data would be shared with qualified individuals working on approved scientific projects following establishment of a data use agreement. Intracranial EEG data are collected during a medical procedure (inpatient monitoring for seizure) and, as such, contain information that could be used to draw inferences about the medical conditions of an individual. The iEEG data, along with demographic data reported in the manuscript, have the potential for use beyond scientific inquiry when they are shared without restrictions. A data transfer and use agreement between the authors’ institution and scientists with a legitimate interest in the dataset reduces the risk of loss of privacy of the research participants who have contributed their neural data to this work. Thus, further anonymized data may be available on request dependent on data transfer agreements and other required collaborative documents.

## ACKNOWLEDGEMENTS

We thank the patients who took part in this study and Ariane E. Rhone, Kirill V. Nourski, Christopher Kovach, Haiming Chen, Emily Dappen and Anna Schwarting for helping with patient consenting, data collection, electrode preparation or for providing resources for the anatomical reconstruction and spike sorting. Funding was provided by the National Science Foundation (SBE-2342847) and National Institutes of Health (S10OD025025; R01DC004290) and Swiss National Science Foundation (#320030-236166 and 320030-227728). NIH BRAIN Initiative U01NS137991 only provided non-human subjects research support. The content is solely the responsibility of the authors and does not necessarily represent the official views of the National Institutes of Health. The funders had no role in study design, data collection and interpretation, or the decision to submit the work for publication.

## AUTHOR CONTRIBUTIONS

Y.A.A., A.T., C.I.P. conceived and designed the study. Y.A.A., J.I.B., R.M.C. and C.G. collected the data. Y.A.A. and H.P. analyzed the data. C.G. performed anatomical MRI reconstructions. H.K. provided patient access and materials. Y.A.A. wrote the original draft of the paper. Y.A.A., H.P., C.I.P., A.T., and J.I.B., edited and revised the paper with feedback and approval from all authors. C.I.P., J.I.B., and M.A.H. were responsible for project administration.

## Declaration of generative AI and AI-assisted technologies in the manuscript preparation process

AI and AI-assisted technologies were not used for writing or revising the manuscript. The authors only used Microsoft Copilot and ChatGPT to identify typographical or grammatical errors, which were reviewed by the authors before being corrected in the manuscript. This is original work, and the authors take full responsibility for the content of the published article.

