## Supplemental Figures for "Comparing intrinsic timescales from neurons to field potentials in the human brain"

**Corresponding authors:** [yaneri-aguilarayala@uiowa.edu](mailto:yaneri-aguilarayala@uiowa.edu), [cipetkov@uiowa.edu.](mailto:cipetkov@uiowa.edu.)

**This file includes:**

Figs. S1 and S2.

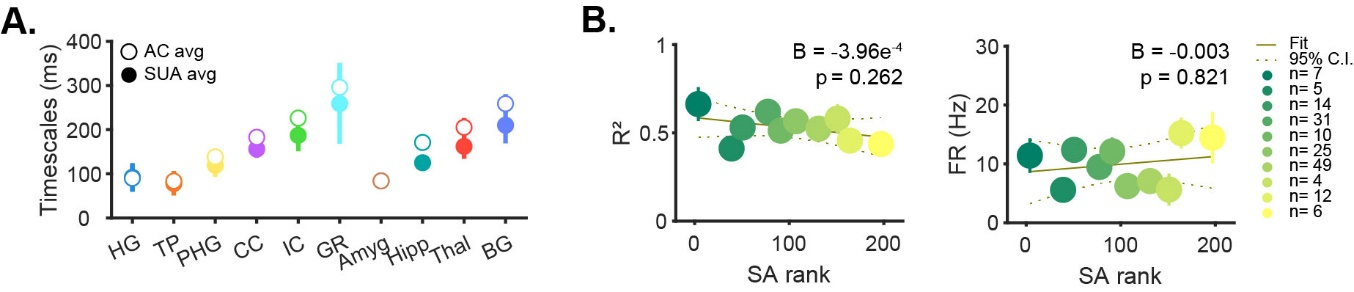

**Figure S1. SUA intrinsic timescales across brain areas and the coefficient of determination and firing rate along the sensorimotor-association hierarchy.**

**(A)** Population timescales per brain area as in Figure 2C but with outliers timescales values removed for the SUA avg estimation.

**(B)** Coefficient of determination (R^2^) and firing rate (FR) across SA-ranks. Same format as in Figure 2I.

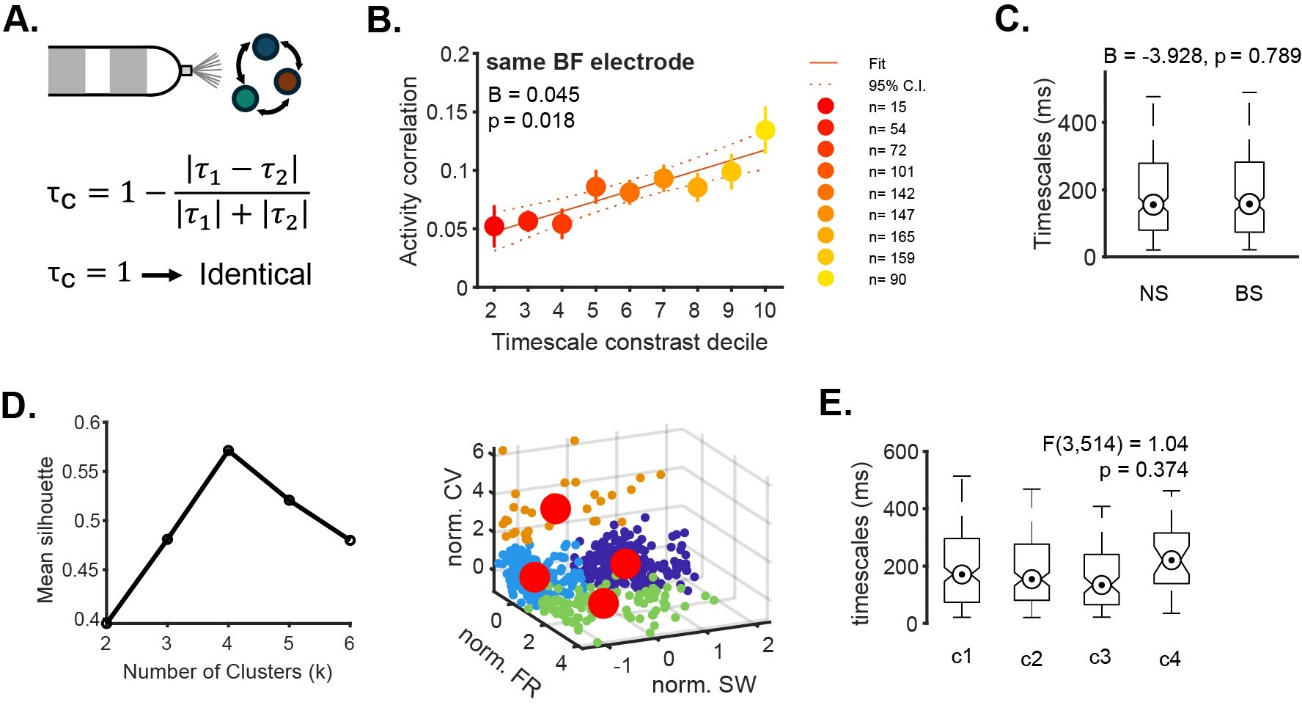

**Figure S2. Functional features of neurons.**

**(A)** Schema of the timescales contrast index (τ_c_) estimated for pairs of neurons recorded with the same Behnke-Fried electrode with eight microwires at the tip.

**(B)** Pairwise activity correlation across timescales contrast indices. Correlation values, grouped by τ_c_ deciles, with a linear regression line and corresponding 95% C.I.s shown for visualization purposes. Error bars represent the SEM across neurons within each decile. The estimated slope (β) and p-value (p) derived from the LME model testing the effect of timescales contrast index on SUA time constants.

**(C)** Effect of the spike waveform type (NS: narrow spike; BS: broad spike) on the SUA time constants. Boxplots of the BS and NS timescales displayed for visualization purposes. The estimated slope (β) and p-value (p) derived from the LME model testing the effect of spike duration on SUA time constants.

**(D)** K-means based clustering of neurons into four clusters based on normalized spiking features; firing regularity estimated by the coefficient of variation of the inter-spike intervals (norm. C.V.), firing rate (norm. F.R.) and peak-to-though spike width (SW).

**(E)** Boxplots of the SUA timescales across the clusters (c1-c4). Box heights correspond to the interquartile range (IQR), horizontal lines within boxes indicate the median, and outer circles indicate outliers. F-statistics and p-value are derived from ANOVA applied to the LME model coefficients to test for an effect of cluster type on time constants.
